# Optimized detection of germline RNAs by single-molecule inexpensive FISH in whole-mount *C. elegans* larvae

**DOI:** 10.64898/2026.12.18.774865

**Authors:** Alexia Billiet, Eric Cornes

## Abstract

Single-molecule fluorescence in situ hybridization (smFISH) approaches allow the visualization and quantification of RNA molecules with subcellular resolution in a wide range of cellular systems and model organisms. However, the performance of smFISH in thick specimens can be affected by variable accessibility of probes to internal tissues, potentially reducing the consistency of transcript detection and quantification. Here, we evaluate the robustness of whole-mount single-molecule inexpensive FISH (smiFISH) for detecting RNA transcripts in the *C. elegans* developing germline. Using a single smiFISH oligo(dT) probe to detect polyadenylated RNAs as an initial benchmark, we characterize a high degree of variability in germline poly(A)+ RNA transcript detection between different individuals. This feature is specific to smiFISH probe assemblies, as no such effect is observed using conventional oligo(dT) smFISH probes and highlight probe accessibility as a critical determinant of RNA detection consistency in whole-mount specimens. We identify specific permeabilization conditions that significantly increase the consistency of germline poly(A)+ RNA detection by smiFISH. We further evaluate the performance of smiFISH probes targeting individual transcripts and show that optimized sample permeabilization increases the simultaneous detection of poly(A)+ and target RNAs within the same germline, as well as overall quality of target RNA signal. We therefore propose that poly(A)+ RNA detection using an oligo(dT) smiFISH probe provides a practical internal quality-control readout for assessing sample permeabilization and overall smiFISH performance in the germline. We provide optimized, stage-specific permeabilization strategies for smiFISH detection in developing *C. elegans* germlines, including a dissection-free mechanical permeabilization of young adult larvae. These optimizations enable the visualization of germline RNA expression patterns at single-molecule resolution using standard widefield fluorescence microscopy.

**Graphical abstract:** 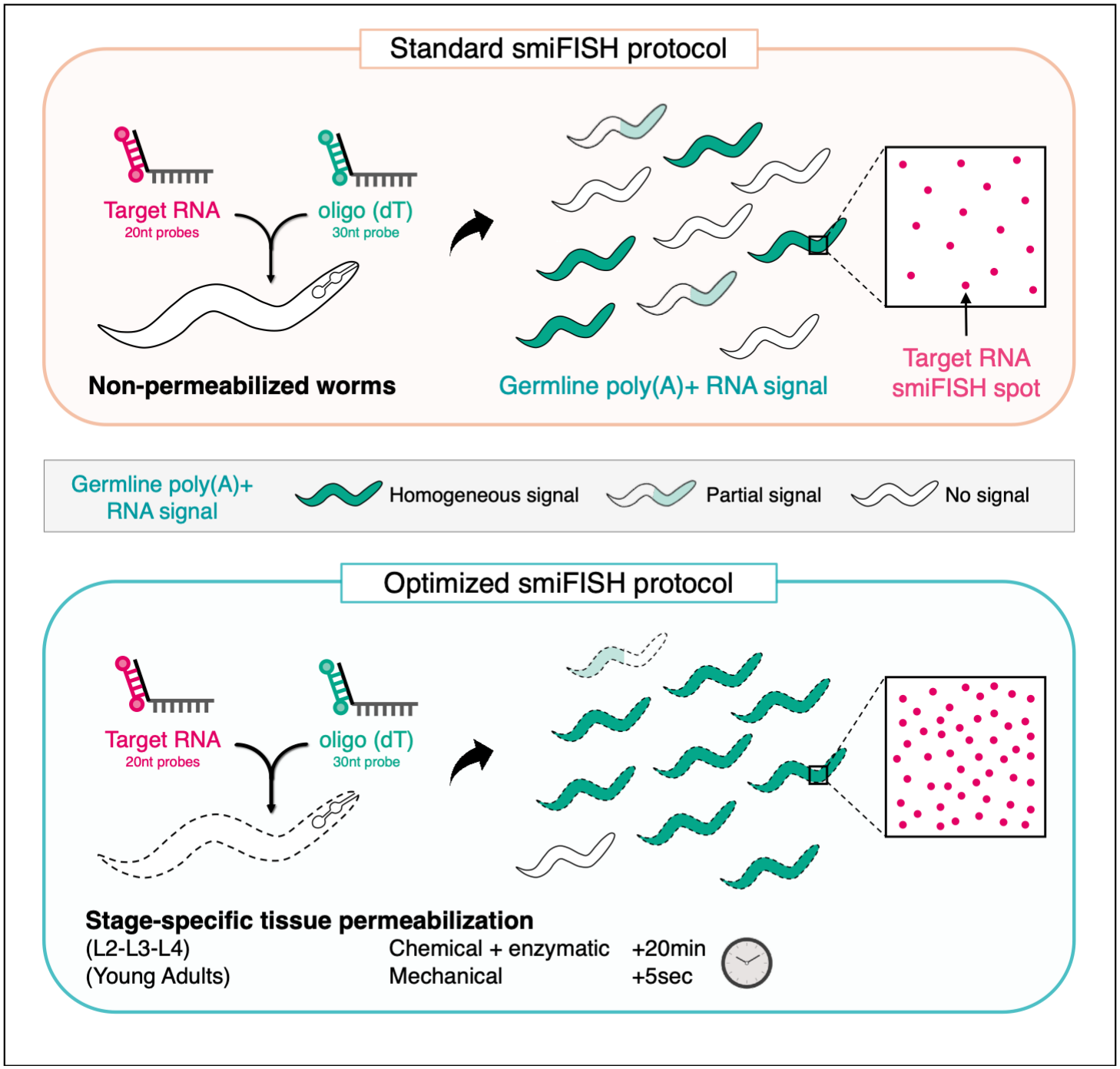

Stage-specific permeabilization strategies enhance the consistency and signal quality of whole-mount smiFISH in developing *C. elegans* germlines.

## Introduction

The study of the spatial distribution of RNA transcripts in cells and tissues provides essential insights regarding the regulation of gene expression during development. *Caenorhabditis elegans*, with its transparent body, invariant lineage, and stereotyped development, is a powerful *in vivo* model for studying the spatial organization of molecules in cells undergoing dynamic developmental transitions. Among the different methodologies well-established in the *C. elegans* toolbox to study gene expression, RNA fluorescence in situ hybridization (FISH) and its derivatives, including single-molecule FISH (smFISH), enable the visualization and quantitative measurement of RNA transcripts at high spatial resolution (Calarco et al. 2025).

In conventional smFISH, multiple distinct fluorescently labeled DNA oligonucleotide probes hybridize to a single transcript, allowing individual RNA molecules to be detected as diffraction-limited fluorescent spots resulting from the cumulated fluorescence signal of the probes after hybridization with the tissue of interest (Raj et al. 2008; Ji and van Oudenaarden 2012) (Figure 1a). However, the cost of synthetizing fluorescently labeled primary probes makes smFISH experiments expensive. Single-molecule inexpensive FISH (smiFISH) represents a flexible and cost-effective alternative to smFISH (Tsanov et al. 2016). In smiFISH, transcript-specific primary probes contain a common overhanging FLAP sequence that serves as a binding site for fluorescently labeled secondary probes. This design separates target recognition from fluorescent labeling, allowing the same secondary probes to be reused across different primary oligos, reducing the cost associated with probe labeling (Figure 1a). Additionally, secondary probes can carry a fluorophore on each 5’ and 3’ ends, therefore increasing the fluorescent signal per oligo. This feature allows for reducing the number of primary oligos required per smiFISH experiment (Tsanov et al. 2016), thereby further lowering experimental costs if the method is used routinely.

**Figure 1:**
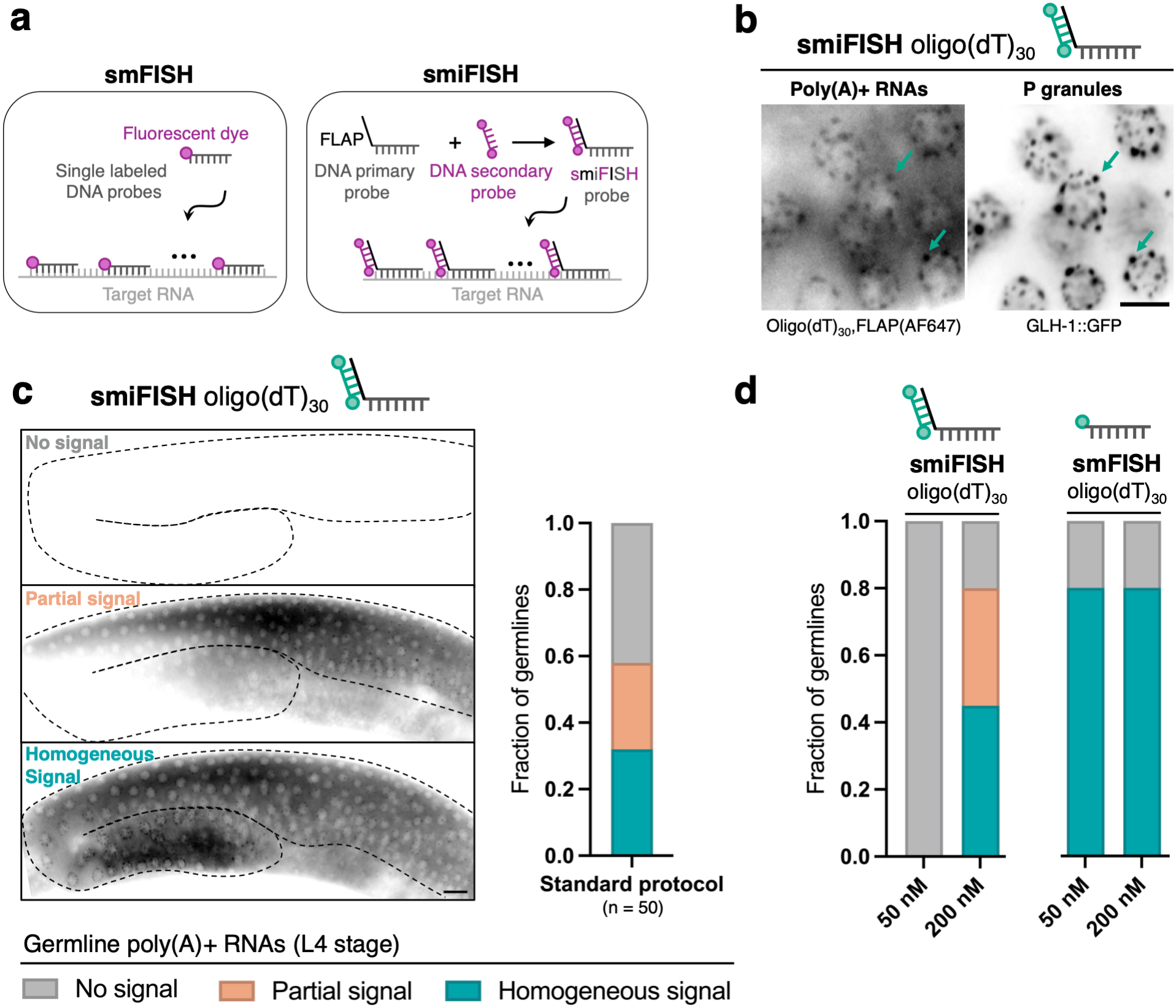
A single oligo(dT)_30_ probe enables the assessment of RNA detection consistency by smiFISH across individual germlines. **(a)** Schematic representations of the principle of RNA detection using Single-molecule fluorescence *in situ* hybridization (smFISH) and Single-molecule inexpensive fluorescence *in situ* hybridization (smiFISH) probes. **(b)** Representative single optical planes of the germline pachytene region from Late L4 GLH-1::GFPworms. Poly(A)+ RNAs are detected using a 30nt oligo(dT) primary probe oligo(dT)_30_ hybridized to secondary probes labeled with two AF647 fluorophores. Scale bar, 5 μm. **(c)** Panel showing a single optical plane of different germlines following poly(A)+ RNA detection using smiFISH oligo(dT) probes (final concentration of primary probe: 200nM). Dotted lines delineate the outline of the germline tissue. Stacked bar plot showing the fraction of germlines displaying different categories of germline poly(A)+ RNA signal. n = 50 germlines screened. **(d)** Stacked bar plot showing the fraction of germlines displaying different categories of poly(A)+ RNA signal, at the indicated final concentration of smiFISH or smFISH oligo(dT) probes. n = 20 germlines screened per condition.

Well-established protocols are available to perform smFISH or smiFISH in *C. elegans* embryos and larvae (Ji and van Oudenaarden 2012; Parker et al. 2021). However, the performance of smiFISH in post-embryonic larval stages has been reported to be less effective (Parker et al. 2021) and can vary depending on the target RNA, the tissue or developmental stage. In this context, the homogeneous diffusion of reagents to internal tissues of fixed animals appears as one of the major challenges affecting worm to worm signal variability in smFISH-related experiments (Wan et al. 2020). This limitation can be particularly exacerbated when studying RNAs expressed in tissues embedded deep within the *C. elegans* body, such as the intestine or the germline.

The hermaphrodite germline of *C. elegans* provides a powerful model for investigating the spatial regulation of gene expression during germ cell differentiation. Germline development originates from two primordial germ cells specified during embryogenesis. Following hatching, these cells resume proliferation during the larval stage 1 (L1) and continue dividing throughout larval development and early adulthood. From L3 stage onwards, germ cells progressively enter meiosis and undergo sex-specific differentiation. In hermaphrodites, the germline initially produces sperm during the L3–L4 stages before switching to oogenesis around the L4-to-adult transition (Young Adult stage). This results in a spatially organized germline in which the position of germ cell nuclei along the distal–proximal axis is directly associated with their differentiation state: mitotic germ cells located at the distal region, and meiotic and differentiating germ cells progressively distributed towards the proximal region (Hubbard and Greenstein 2005; Lints and Hall 2009). At the subcellular scale, many factors involved in the control of germline RNA stability and translation localize to specific RNA-rich condensates, such as perinuclear P granules, which have been implicated in the regulation of RNA metabolism and the maintenance of germ cell integrity (Phillips and Updike 2022)

To overcome the limitations caused by poor tissue accessibility, germline smFISH/smiFISH protocols often rely on manual gonad dissection prior to probe hybridization (Lee et al. 2017). Dissection-based protocols get rid of the worm cuticle which may be one of the main barriers affecting homogeneous reagent diffusion and allow for the extraction of the gonads, where probes can be directly hybridized. This approach is particularly suitable for adult animals, whose relatively large gonads can be readily isolated while preserving their overall tissue organization. In contrast, dissecting the smaller gonads of developing larvae is technically challenging, time consuming and increases the risk of tissue damage and loss of spatial information. Moreover, manual gonad dissection is inherently low-throughput, making it less suitable for routine and large-scale analysis. These limitations therefore restrict the applicability of dissection-based protocols for investigating the dynamic changes in gene expression that occur during germline development

In this context, whole-mount smiFISH on intact animals could offer a cost-effective and accessible alternative for studying germline gene regulation during post-embryonic development, but its performance in the germline has not been systematically characterized.

## Results

### Variable and incomplete detection of germline poly(A)+ RNAs using whole-mount smiFISH

To evaluate the performance of germline smiFISH in whole worms, we used a 30nt long oligo(dT) primary probe to detect polyadenylated RNAs (poly(A)+ RNAs). This primary probe was coupled to a secondary probe labeled with an AF647 fluorophore at both its 5’ and 3’ ends, allowing us to assess poly(A)+ RNA distribution in the germline. Poly(A)+ RNAs are abundant in the germline and appear particularly enriched in perinuclear P granule condensates (A. Schisa et al. 2001). We reasoned that this well-characterized expression pattern provides both tissue-level and subcellular readouts of global RNA detection from a single probe. We therefore used poly(A)+ RNA detection as initial benchmark to evaluate the effectivity of smiFISH in the intact germline.

For this, we performed the standard smFISH protocol (Ji and van Oudenaarden 2012) in synchronized L4 larvae carrying an endogenous fluorescently tagged version of *glh-1* (GLH-1::GFP), which encodes a DEAD-box RNA helicase that localizes to P granules and is commonly used as a P-granule marker (Marnik et al. 2019). As expected, the resulting poly(A)+ RNA signal displayed a perinuclear distribution in germ cells and largely overlapped with fluorescent signals from the endogenous P granule marker (Figure 1b). However, analysis of individual germlines revealed substantial worm to worm variability in poly(A)+ RNA detection (Figure 1c). Only approximately one third (n=16/50) of germlines analyzed displayed homogeneous perinuclear poly(A)+ RNA signal throughout the tissue. In the remaining germlines, perinuclear poly(A)+ RNA signal was either detected partially, resulting in heterogeneous staining (n=13/50), or was not detected at all (n=21/50).

To determine whether this effect was specific to the smiFISH probe design, we compared germline poly(A)+ RNA detection using either smiFISH or smFISH oligo(dT) probes at different concentrations within the range recommended for *C. elegans* (Lee et al. 2017) (Figure 1d). At primary probe concentration of 50 nM, most of the germlines examined using an smFISH probe displayed homogeneous poly(A)+ RNA signal (n=16/20), whereas no detectable signal was observed in any of the germlines analyzed using smiFISH probes (n=20), indicating a marked difference in germline poly(A)+ RNA detection between the two probe designs. Using a probe concentration of 200 nM increased the fraction of germlines displaying homogeneous poly(A)+ RNA signal by smiFISH to almost half (n=9/20), consistent with the degree of variability observed in our initial test (Figure 1c). In contrast, increasing the smFISH oligo(dT) probe concentration to 200nM had no substantial effect on the fraction of germlines displaying homogeneous poly(A)+ RNA signal (n=16/20) compared to 50nM. Still, at 200nM of primary probe concentration, homogeneous germline poly(A)+ RNA signals were observed 1.8 times more frequently with smFISH than smiFISH oligo(dT) probes.

We therefore concluded that germline poly(A)+ RNA detection using smiFISH oligo(dT) probes is less efficient than detection using conventional smFISH probes in whole-worm mounts.

### A combination of chemical and enzymatic tissue permeabilization improves the consistency of germline poly(A)+ RNA detection by smiFISH

We hypothesized that the reduced performance of smiFISH oligo(dT) probes could result from limited penetration of large pre-assembled primary–secondary oligo complexes (Figure 1a) into the internal worm tissues. We therefore tested whether increasing tissue permeabilization could improve germline poly(A)+ RNA detection by smiFISH oligo(dT) probes. For this, we surveyed published protocols for poly(A)+ RNA or individual RNA detection by smFISH or smiFISH in *C. elegans* larvae, dissected germlines or other thick specimens. We found that commonly used permeabilization strategies involved either a wash with Triton X-100 before ethanol permeabilization (Lee et al. 2017; Lu et al. 2025; Shi et al. 2025) or a mild proteinase K digestion (Trcek et al. 2017; Cardona et al. 2023; Parker and Parker 2025) after ethanol permeabilization (Figure 2a).

**Figure 2:**
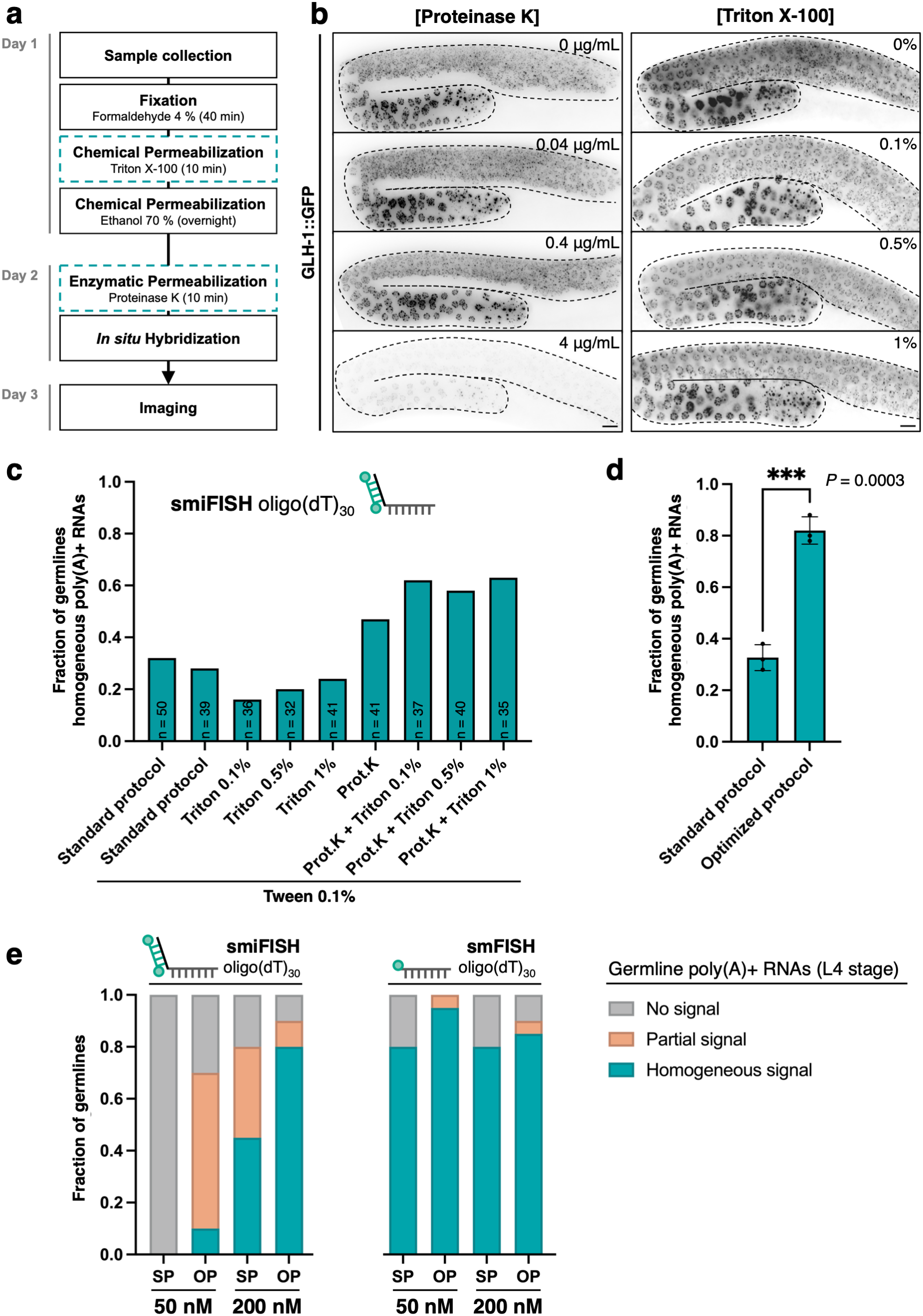
Introducing two additional permeabilization steps improves the consistency of germline poly(A)+ RNA detection by smiFISH. **(a)** Simplified workflow of the standard smiFISH protocol in *C. elegans* worms, highlighting the two supplementary permeabilization steps, a 10min Triton X-100 wash and 10min proteinase K treatment. **(b)** (Left) Panel showing a representative maximum intensity Z-stack projections of germlines following proteinase K treatment at the indicated concentrations. (Right) Panel showing a representative single optical plane of germlines following Triton X-100 treatment at the indicated concentrations. Scale bars, 10 μm. **(c)** Bar plot showing the fraction of germlines displaying homogeneous germline poly(A)+ RNA signals at the indicated permeabilization conditions. When indicated, Prot.K treatment was performed always at 0.4 μg/mL. **(d)** Bar plot showing the fraction of germlines displaying homogeneous germline poly(A)+ RNA signals, processed using standard or optimized permeabilization conditions in three biological replicates. At least n = 50 worms were analyzed in each biological replicate. P value was calculated using an unpaired two-tailed Student’s t-test. **(e)** Stacked bar plot showing the fraction of germlines with different poly(A)+ RNA signal patterns after using the standard protocol (SP) or optimized permeabilization protocol (OP). Duplex smiFISH probes or single smFISH probes were used at the indicated concentrations at the indicated final concentration of smiFISH or smFISH oligo(dT) probes. n = 20 germlines screened per condition.

Based on this information, we decided to assess the effect of additional sample permeabilization by Triton X-100 and proteinase K on germline poly(A)+ RNA detection using smiFISH oligo(dT) probes. We first determined the range of Triton X-100 and proteinase K conditions that preserved germline integrity (Figure 2a), using GLH-1::GFP fluorescence from P granules as a general readout of protein and tissue preservation. A 10 minutes proteinase K treatment at 4 µg/mL resulted in loss of P-granule signal from L4 stage germlines, whereas lower concentrations (0.04–0.4 µg/mL) preserved P-granule morphology (Figure 2a). Based on these results, 0.4 µg/mL proteinase K was selected as for subsequent permeabilization tests. In contrast, incubation with 0.1–1% Triton X-100 did not produce any apparent alterations in germline morphology and was also included in subsequent permeabilization tests. We noticed that adding 0.1% Tween to the washing solution improves sample recovery during washing steps without affecting oligo(dT) smiFISH (Figure 2b). We therefore included this modification in all the subsequent tests.

To evaluate the effect of sample permeabilization on germline poly(A)+ RNA detection by smiFISH, we tested a series of conditions consisting in introducing either a wash with increasing concentrations of Triton X-100, a short incubation with 0.4 µg/mL proteinase K, or a combination of both treatments into the standard smFISH protocol and quantified the proportion of germlines displaying homogeneous poly(A)+ RNA signal (Figure 2b). Among all the conditions tested, a wash with Triton X-100 combined to a 0.4 µg/mL proteinase K treatment increased the proportion of germlines displaying homogeneous poly(A)+ signal by approximately two-fold compared with the standard protocol.

To test the reproducibility of this result, we compared the performance of the optimized permeabilization protocol against the standard protocol across three biological replicates using freshly prepared buffers (Figure 2c). The optimized protocol resulted in a consistent and significant, more than 2.5-fold increase in the proportion of germlines displaying homogeneous germline poly(A)+ RNA signal detected by smiFISH oligo(dT) probes compared with the standard protocol, with homogeneous signal consistently detected in the majority of germlines scored (41 ± 3, n=50. Mean ± standard deviation from 3 biological replicates). We then compared again the performance of the optimized and standard protocols for germline poly(A)+ RNA detection using different concentrations of smiFISH or smFISH oligo(dT) probes (Figure 2d). For smFISH probes, the optimized protocol resulted in only a modest improvement, with homogeneous poly(A)+ RNA signals to nearly all germlines at both final probe concentrations of 50 nM (n=19/20) and 200nM (n=17/20).

These results show that although improved sample permeabilization may enhance smFISH performance, the effect is relatively limited and does not correlate with probe concentration. In contrast, the effects of protocol optimization were more pronounced when using smiFISH probes. Whereas only a small fraction of germlines displayed a homogeneous poly(A)+ RNA signal at 50 nM (n=2/20), this fraction increased eightfold at 200nM (n=16/20). At 200nM oligo(dT) smiFISH probes, the fraction of germlines displaying homogeneous poly(A)+ RNA signal was approximately 1.8 times that observed using the standard protocol at the same probe concentration (n=9/20).

From these results we concluded that optimized permeabilization conditions substantially improve the consistency of germline poly(A)+ RNA detection using smiFISH oligo(dT) probes. At a concentration of 200nM oligo(dT), germline poly(A)+ RNA smiFISH achieved a level of performance comparable to that of conventional smFISH in whole mount L4 animals.

### Poly(A)+ RNA staining is a reliable predictor of overall smiFISH performance in the germline

To test the effect of the optimized protocol on the detection of individual RNAs, we selected three germline-specific transcripts: *pos-1, glh-1,* and the long non-coding RNA *linc-7,* that has been recently shown to localize to P granules (Falk et al. 2025). For each RNA, 24 to 30 target-specific smiFISH probes labeled with Cy3 were hybridized together with smiFISH oligo(dT) probes labeled with AF647 in the same animals, using poly(A)+ RNA signals to serve as an internal reference for sample permeabilization efficiency (Figure 3a).

**Figure 3:**
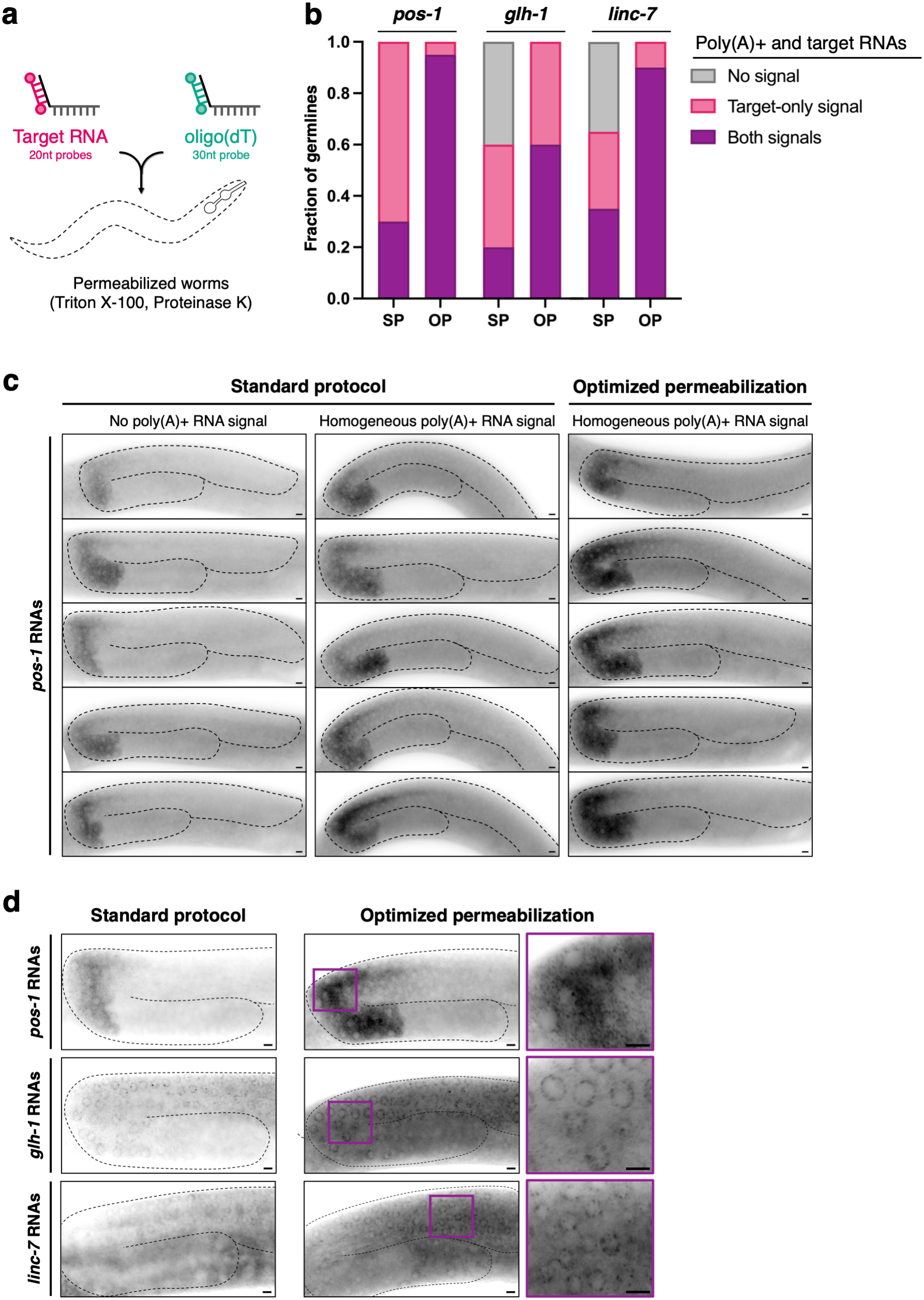
Homogeneous poly(A)+ RNA staining is a reliable readout of sample permeabilization and overall smiFISH signal quality in the germline. **a)** Schematic representation of the multiplexed smiFISH tests. Bar plot showing the fraction of germlines with different type of signals observed following either the standard protocol (SP) or the optimized permeabilization protocol (OP). n= 20 germlines tested per condition **(b)** Single optical plane of germlines showing *pos-1* RNA expression patterns in germlines processed from the indicated protocols. Germlines were separated in different categories based on the presence or absence of homogeneous poly(A)+ RNA signal. Scale bar, 5 μm.**(c)** Single optical plane of germlines showing RNA expression patterns for the indicated RNA targets from germlines processed from the indicated protocols. Scale bar,5 μm.

We then assessed the proportion of germlines displaying homogeneous poly(A)+ RNA and detectable target-specific RNA signals. Using the standard protocol, approximately one third of germlines displayed homogeneous poly(A)+ RNA signal, as expected from our previous tests. In these poly(A)+ RNA positive germlines we always observed the fluorescence signal corresponding to the target RNA. In the remaining germlines with no homogeneous poly(A)+ RNA signal we observed a fraction expressing only the target RNA and, in some cases, an additional category where neither poly(A)+ and target RNA signals were detected. Applying the optimized protocol on worms from the same samples, resulted in a consistent threefold increase in the proportion of germlines displaying both homogeneous poly(A)+ RNA signal and detectable target RNA across the three target RNAs tested, compared to the standard protocol. For example, almost all germlines (n=19/20) displayed both homogeneous poly(A)+ RNA together with detectable *pos-1* RNA signals when using the optimized protocol, compared to approximately one third (n=6/20) using the standard protocol. A similar effect was observed for *glh-1* and *linc-7.* These results suggest that 30-nt-long primary oligo(dT) probes exhibit lower smiFISH efficiency than standard 20-nt-long primary probe pools targeting specific RNAs. However, optimized permeabilization conditions improve the multiplexing of oligo(dT) and target RNA smiFISH probes within the same animal.

We next investigated whether increased sample permeabilization, defined as the proportion of germlines displaying multiplexed poly(A)+ and target RNA signals, could account for differences in overall target RNA signal quality (Figure 3b). Regardless of the protocol used, we observed *pos-1* smiFISH signals enriched in the germline loop (Figure 3b). However, *pos-1* signal intensity was consistently and qualitatively higher in worms treated with the optimized protocol than in those treated with the standard protocol. Interestingly, when we restricted our analysis of *pos-1* RNA expression observed using the standard protocol to germlines selected based on the presence of a homogeneous poly(A)+ RNA signal (Supplementary Figure 1), we observed a substantial increase in signal intensity. Under these conditions, *pos-1* RNA expression levels more closely resembled those obtained with the optimized protocol, although they remained lower (Figure 3b).

Similar observations were made when we extended our analysis to *glh-1* and *linc-7* RNAs (Figure 3c). Using the standard protocol, we observed cytoplasmic and perinuclear *glh-1* signals throughout the germline, whereas *linc-7* signals were predominantly perinuclear in earlier stages of germ cell differentiation, consistent with its reported expression pattern (Falk et al. 2025). However, the corresponding smiFISH signals observed using identical acquisition parameters were stronger in germlines processed using the optimized protocol, revealing brighter and more readily distinguishable individual and aggregated spots, as well as broader regions of RNA expression at the tissue level. Together, these results demonstrate that optimized permeabilization also improves the detection of individual germline RNAs by smiFISH in whole-mount *C. elegans* samples, and show that germline poly(A)+ RNA staining is a reliable predictor of overall smiFISH performance in multiplexed experiments.

### Stage-specific permeabilization strategies enable robust, dissection-free smiFISH in the germline throughout development

Finally, we wondered whether optimized sample permeabilization could ensure germline smiFISH efficiency across developmental stages. To address this, we performed smiFISH using an oligo(dT) probe in worm populations synchronized at different developmental stages. We observed substantial variability in germline poly(A)+ RNA detection depending on the developmental stage, with arrested L1 larvae and young adults showing no detectable germline poly(A)+ RNA signals (Figure 4a). Quantitative comparisons revealed an overall decline in oligo(dT) smiFISH performance in the germline during larval development (Figure 4b): in L2–L3 larvae, smiFISH performed well, with the majority of germlines displaying homogeneous poly(A)+ RNA signals. Detection efficiency decreased slightly in L4 larvae, reaching levels comparable those observed in previous tests. However, no poly(A)+ RNA signals were observed in any individual scored at the arrested L1 or Young Adult stages. We investigated whether increasing proteinase K concentrations could improve sample permeabilization at the arrested L1 and young adult larvae. However, arrested L1 larvae proved particularly difficult to handle during these experiments; therefore, we focused our optimization efforts exclusively on young adults. At concentrations of up to 80 µg/mL (n = 50 germlines examined), we failed to consistently obtain homogeneous poly(A)+ RNA signals. At this proteinase K concentration, we observed two distinct outcomes in terms of P granule preservation and tissue integrity. In most germlines, P granules remained detectable, suggesting that proteinase K treatment was insufficient to achieve effective probe accessibility. In contrast, a minority of germlines displayed dim P granule signals accompanied by poor tissue integrity and homogeneous but not perinuclear poly(A)+ RNA staining (data not shown). Interestingly, homogeneous and perinuclear poly(A)+ RNA signals were occasionally observed in individuals exhibiting mechanical tissue disruption. This observation prompted us to investigate whether controlled mechanical permeabilization could improve oligo(dT) probe accessibility and germline smiFISH in young adults. To test this, ethanol-permeabilized worms were subjected to mild mechanical disruption using a bead-beating homogenizer. This treatment induced partial and stochastic tissue disruption while preserving the overall integrity of the worms (Figure 4c). Given the bilateral organization of the gonad, at least one of the two gonad arms generally retained sufficient tissue integrity for subsequent analysis. We then performed multiplexed smFISH using oligo(dT) probes together with probes targeting an oogenic-enriched transcript (*pos-1* or *rme-2)*. Mechanically disrupted worms displayed homogeneous poly(A)+ RNA signals in their intact germlines, together with robust detection of either *pos-1* or *rme-2* transcripts, without requiring any additional chemical or enzymatic permeabilization (Figure 4d).

**Figure 4:**
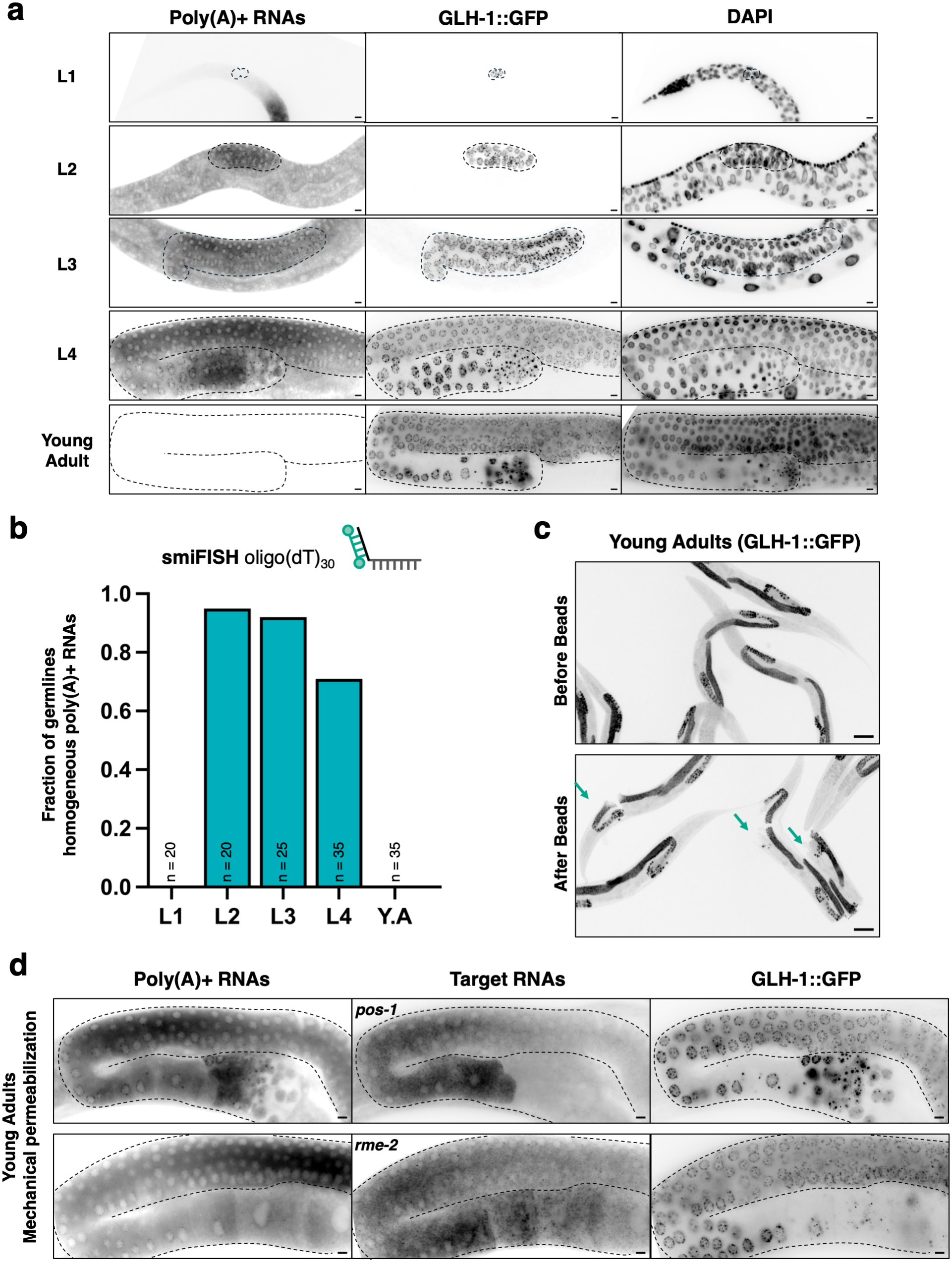
Mechanical worm permeabilization enables consistent smiFISH in Young Adult germlines. **(a)** Panel showing a single optical plane of animals at the indicated developmental stages following poly(A)+ RNA detection using smiFISH oligo(dT) probes (final concentration 200nM). Optimized protocol using Triton X-100 (0.1%) and proteinase K treatment 0.4μg/mL. Dotted lines outline the germline tissue defined by the GLH-1::GFP marker and DAPI staining. Scale bar, 5 μm. **(b)** Bar plot showing the fraction of germlines displaying homogeneous germline poly(A)+ RNA signals at the indicated developmental stages after using the optimized permeabilization protocol. n represents the total number of germlines scored per condition. **(c)** Young adult worms before (top) and after (bottom) mechanical permeabilization using bead beating. Black signal corresponds to GLH-1::GFP fluorescence from the germline. Green arrows indicate fractured worms. Scale bars, 50 μm. **(d)** Single optical plane of permeabilized Young Adult worms selected based on homogeneous poly(A)+RNAs signal in the germline. RNA expression patterns for the indicated RNAs were obtained after processing the samples using the standard protocol. Scale bars, 5 μm.

These results show that the performance of germline smiFISH varies across developmental stages and that this variability can be overcome using stage-specific permeabilization strategies.

## Discussion

When investigating gene expression patterns using RNA FISH-based approaches, a major set of experimental controls relate to establishing probe specificity (Ji and van Oudenaarden 2012). For example, the use of deletion mutants lacking the targeted transcript or RNA interference can provide evidence that a detected signal is specific to the RNA of interest. However, probe specificity alone does not establish that the observed expression pattern fully represents the underlying distribution of the transcript. This also depends on the sensitivity, robustness, and reproducibility of the detection method. This distinction is particularly important when studying transcripts with previously uncharacterized expression patterns.

Our results using a single oligo(dT) probe show that germline RNA detection in whole mount *C. elegans* larvae using pre-assembled smiFISH probes is highly variable across individuals. To solve this issue, we show that adding a combination of chemical and enzymatic permeabilization steps to the standard protocol (Ji and van Oudenaarden 2012) substantially improve consistent RNA detection in the germline using smiFISH probes, confirming that probe accessibility is the main barrier to achieve consistent smiFISH results. The optimized permeabilization procedure represents 20 additional minutes of sample incubation to the standard protocol, yet markedly increases the proportion of germlines with homogeneously detected poly(A)+ RNAs, which can therefore be used as a readout of sample permeabilization efficiency.

Multiplexed smiFISH experiments revealed that oligo(dT) probes are less efficient at detecting poly(A)+ RNA than probe pools targeting specific transcripts. One possible explanation for this difference is the distinct length of the primary probes: oligo(dT) probes used in this study are 30 nt long, whereas the target-specific probes are 20 nt long. However, we currently lack experimental evidence to establish whether probe length accounts for the observed difference. Importantly, optimized permeabilization increased the proportion of individuals displaying both poly(A)+ and target RNA signals in the germline, and this readout was a reliable predictor of improved smiFISH performance. These observations suggest that at least part of the variability in poly(A)+ RNA signal detected using smiFISH oligo(dT) probes reflects differences in overall probe accessibility between individual germlines, which directly affect RNA detection efficiency, independently on oligonucleotide length. We therefore propose that poly(A)+ RNA detection using a smiFISH oligo(dT)_30_ probe can serve as a practical internal quality-control measure to assess both sample permeabilization and overall germline smiFISH performance in whole-mount *C. elegans* samples. This approach may be particularly useful when investigating transcripts with previously uncharacterized expression patterns, where a weak or absent signal in different cellular contexts could reflect either genuine absence of the transcript or inefficient RNA detection. A detailed version of the optimized permeabilization protocol, with comments on critical aspects affecting smiFISH performance in developing *C. elegans* larvae is available in Supplementary File 1.

Importantly, optimized permeabilization is not efficient in arrested L1 and young adult larvae. We speculate that compositional and structural changes in the worm cuticle throughout development (Sundaram and Pujol 2024) might influence probe accessibility to internal tissues, and could explain the observed differences. Therefore, developing stage-specific permeabilization strategies appears as an essential step for whole-mount smFISH-related approaches. In this line, freeze-cracking permeabilization strategies have already proven to increase germline smFISH signals in L1 larvae (Carpenter et al. 2021). Similarly, we propose a rapid and simple mechanical lysis permeabilization step in young adults, that we think represent an appropriate time-efficient alternative to germline dissection.

Overall, stage-specific sample permeabilization enhances the visualization of different germline RNAs detected by smiFISH, enabling the resolution of individual puncta and the observation of RNA accumulation within germline condensates. Although no specific image-processing or quantitative analysis was performed in this study, optimized permeabilization strategies enable high-quality smiFISH imaging from whole-mount samples, providing a basis for deeper analyses of germline RNA expression and spatial distribution using standard widefield microscopy in combination with image deconvolution (Wernersson et al. 2024) and/or dedicated softwares for quantitative analysis (Bahry et al. 2022; Imbert et al. 2022; John and Lee 2025).

In contrast to smiFISH, smFISH oligo(dT) probes give highly consistent results for detecting poly(A)+ RNAs in the L4 germline. This result was independent on the protocol used and suggest that using smFISH probes might be the best choice to detect germline RNAs in whole mount *C. elegans* samples. However, the current cost of synthesizing 20-40 fluorescently labeled single probes limits the routine usage of this method. For the same price range, 3 to 5 different target RNAs can be analyzed by smiFISH using a similar number of primary probes, the difference depending whether including or not the price of purchasing a dual labeled secondary probe for the first time. In this context, the optimizations to the standard smFISH protocol presented here would allow to adopt smiFISH as a routine methodology in any laboratory interested in studying the spatial organization of RNA expression during *C. elegans* post-embryonic development.

More broadly, the strategies described here may also benefit the adaptation of whole-mount smFISH/smiFISH in other thick specimens or other smFISH-derived methodologies that rely on amplified or longer oligonucleotides sequences, such as Hybridization Chain Reaction recently implemented in *C. elegans* (Sheardown et al. 2026), high-throughput smFISH (HT-smFISH) (Safieddine et al. 2023) and signal amplification by exchange reaction (SABER) (Kishi et al. 2019), for which probe accessibility may represent an additional limitation. Whether the smiFISH optimizations presented here can contribute to implement these strategies in whole mount *C. elegans* samples, remains to be experimentally determined.

### Limitations of the study

The permeabilization strategies described in this study were evaluated in the context of germline-specific smiFISH, and their performance has not yet been systematically assessed in other tissues of the worm. Therefore, smiFISH protocols may already perform well in specific post-embryonic somatic cell types without requiring any additional permeabilization or may require specific adaptations depending on the tissue and developmental stage under investigation. Nevertheless, our results provide empirical evidence of parameters that can influence smiFISH performance in whole-mount samples and may serve as a useful reference for optimizing smiFISH protocols across different tissues and developmental contexts.

## Materials and Methods

### *C. elegans* maintenance

Worms were maintained in Nematode Growth Medium (NGM) plates seeded with *E. coli* OP50 at 20°C following standard procedures (Stiernagle 2006). To obtain developmentally synchronized worm populations, mixed-stage worms were collected and subjected to a mild hypochlorite treatment (0.5% sodium hypochlorite, 1M NaOH) for 5 minutes to dissolve larval and adult worm tissues while retaining unhatched embryos. Following an overnight incubation at 20°C in 1X M9 buffer, 50.000 synchronized arrested L1 larvae were transferred to NGM plates seeded with a 100X *E.coli* OP50 bacterial culture and incubated for approximately 22, 34, 44, 52 h to obtain large populations of larvae synchronized at L2, L3, L4 and Young Adult stages respectively. Larval stages were determined based on morphological features of the vulva and germline. All experiments were performed using the DUP64 *glh-1(sam24[glh-1::gfp::3xFlag]) I* strain, in which the P granule protein GLH-1 is endogenously tagged to a GFP::3xFLAG epitope (Andralojc et al. 2017).

### smFISH and smiFISH probe design

Fluorescently labeled oligo(dT)_30_ smFISH probes (TTTTTTTTTTTTTTTTTTTTTTTTTTTTTT/3AlexF647N/) were ordered as custom DNA oligonucleotides from Integrated DNA Technologies (IDT).

smiFISH probes were designed according to (Tsanov et al. 2016). Briefly, probe sets consisted of (24 to 30) unlabeled primary oligonucleotides carrying either a FLAP X (CACTGAGTCCAGCTCGAAACTTAGGAGG) or FLAP Y (TTACACTCGGACCTCGTCGACATGCATT) sequence at their 3′ end. These primary oligonucleotides were pre-hybridized with fluorescently labeled secondary oligonucleotides complementary to the corresponding FLAP sequence. The *pos-1* and *glh-1* smiFISH probe sets were designed using the Stellaris Probe Designer (Biosearch Technologies). The *linc-7* probe sequences were obtained from J. Tzur, as described in (Falk et al. 2025).

All smiFISH primary probes, were ordered from IDT as oligo pools except Oligo(dT)_30_ which was ordered as a custom DNA oligonucleotide. A complete list of oligonucleotides used in this study is available in Supplementary Table 1.

### Standard protocol for single-molecule fluorescent in-situ hybridization

Standard protocol in *C. elegans* larvae was performed as in (Ji and van Oudenaarden 2012) with minor modifications. Synchronized L4 worms were collected and washed with Ultrapure H2O. Worms were fixed on 3.7% Formaldehyde for 40 min at 20°C, washed and stored in 70% Ethanol for several days at 4°C. Before hybridization, samples were washed and resuspended in Hybridization Buffer containing the fluorescence probes duplexes. Hybridization was performed overnight at 37°C. The next day, samples were washed, mixed with Vectashield Gold mounting media containing DAPI. A step-by-step version of the smFISH protocol including optimized chemical and enzymatic permeabilization conditions is available in Supplementary File 1.

### Mechanical permeabilization of Young Adults

Young adults were processed following the standard protocol. After ethanol permeabilization, 1 mL aliquot of young adults suspended in ethanol was transferred to a 2 mL pre-filled bead mill tube (Fisher Scientific, Cat. No. 15555799) containing 1.4 mm ceramic beads. Samples were subjected to mechanical disruption by bead beating for 5 s at 5,000 rpm using a Precellys homogenizer (Bertin Technologies). Following mechanical permeabilization, samples were processed according to the standard smFISH protocol without any further modifications.

### Image acquisition and analysis

Single or multiple stack images were acquired for different fluorescent channels on a Zeiss Axio Imager Z1 microscope equipped with a Hamamatsu ORCA Fusion BT digital camera and Zen software. All images were acquired using a Plan-Apochromat 63x/1.40 Oil objective. To facilitate comparisons across different permeabilization conditions and minimize variation in gene expression patterns associated with developmental stage, synchronized worm populations were first screened using the Advanced Tile Scan function in ZEN software at 10× magnification. Only mid-to-late and late L4 worms were selected based on DAPI and GLH-1::GFP fluorescence from the germline. After selection of the developmentally staged individuals, images were acquired automatically in all relevant fluorescent channels. Worms were imaged as z-stacks with a step size of 0.24 µm for all channels. For each figure pannel, samples were prepared in parallel the same day, and images were acquired at identical acquisition parameters for each channel. Raw images were processed using Fiji software for basic adjustment of brightness and contrast. No additional image processing was performed.

## Data availability

The authors affirm that all data necessary for confirming the conclusions of the article are present within the article, figures, and tables. Reagents or strains are available upon request.

## Supplementary materials

**Supplementary Figure 1 related to Figure 3.**
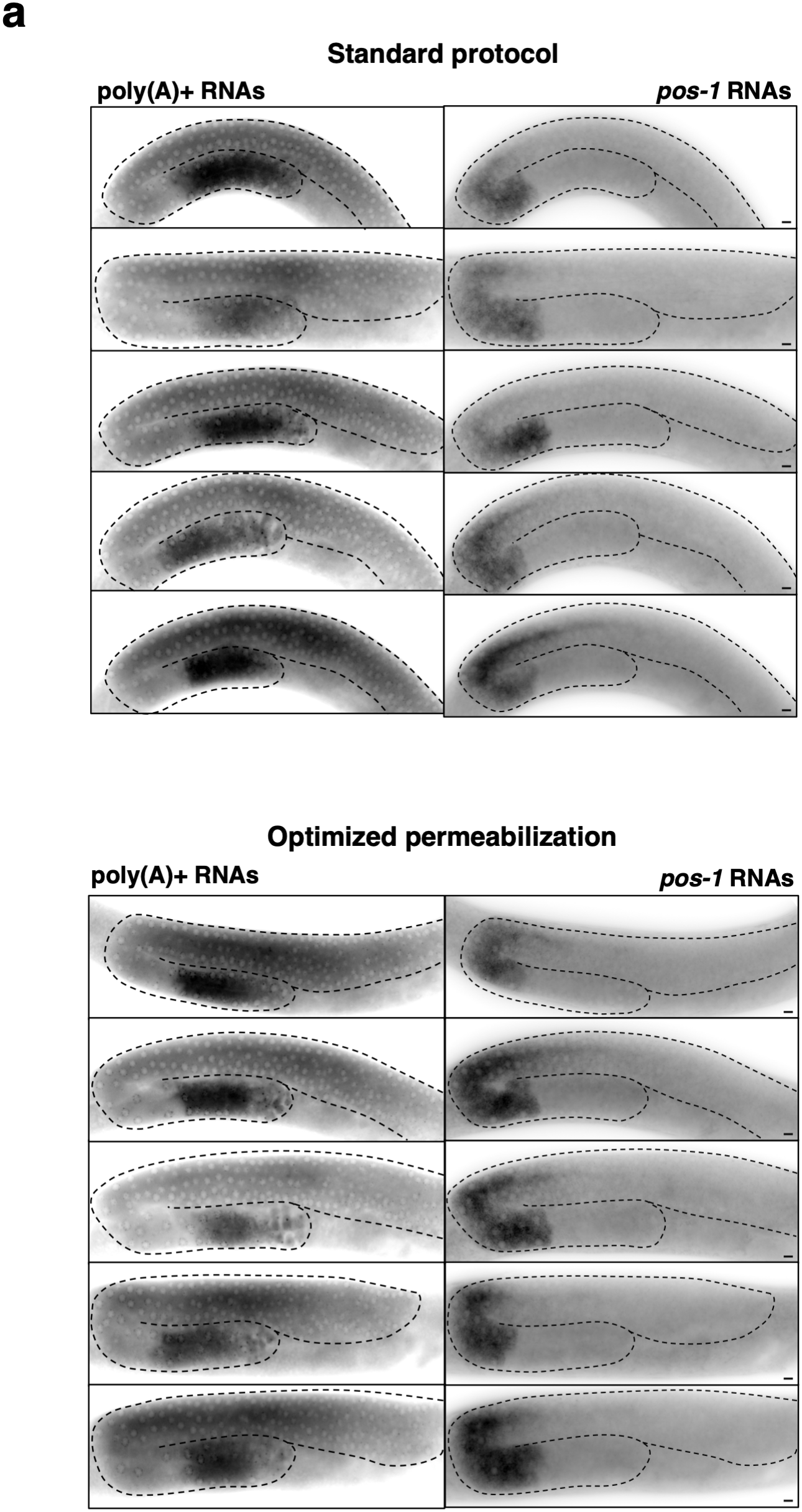
poly(A)+ RNA smiFISH signals from germlines shown in Figure 3c.

Supplementary File 1 – Detailed protocol for optimized smFISH for germline RNA detection in *C. elegans* larvae.

Supplementary Table 1 – List of oligonucleotide sequences used in this study.

Supplementary Table 2 – Raw counts of germline poly(A)+ RNA patterns for each figure panel.

## Acknowledgements

The DUP64 strain used in this study was kindly provided by Dustin Updike (MDI Biological Laboratory). We also thank D. Dupuy (INSERM U1212) and members of his team for discussions on the manuscript and sharing of equipment to perform this study. This project was funded by Inserm and CNRS Biology through the ATIP-Avenir program, and by Région Nouvelle Aquitaine (AAPR2025I-2025-40708810). EC was supported by the ATIP-Avenir program of Inserm and CNRS Biology. A.B was supported by a doctoral fellowship jointly funded by the Région Nouvelle-Aquitaine and Inserm (AAPR2025A-2025-40708610).

## Author contributions

A.B and E.C conceived the project and designed the experiments. A.B performed the experiments, analyzed the data and prepared all the figures. A.B and E.C wrote the manuscript.

