## Supplementary File 1 for "Optimized detection of germline RNAs by single-molecule inexpensive FISH in whole-mount *C. elegans* larvae"

#### I. smiFISH and smFISH probes design and stock preparation

##### Primary probes (smFISH and smiFISH)

- smFISH and smiFISH probes can be designed using the Stellaris Probe Designer tool and ordered from Integrated DNA Technologies (IDT) either in 96-well plates and delivered frozen in TE buffer (final concentration of 100 µM) or lyophilized as a premixed oligo pool “oPools”.

- For 96-well plates, mix equal volumes of each primary probe to prepare an equimolar master mix and dilute in TE buffer to reach a final concentration of 0.833 µM for each individual probe.

*Note: For 24 primary probe set, mix 1 µL of each probe and dilute 5X in TE buffer*

- For the lyophilized premixed oligo pool, resuspend in TE buffer to reach a final concentration of 0.833 µM for each individual probe.

*Note: For a 24 primary probe set, oPools at 50 pmol per probe, resuspend in 60 µL of TE buffer.*

- For single lyophilized oligo(dT) smiFISH or smFISH probes, resuspend in TE buffer to reach a final concentration of 100 µM.

*Note: smFISH can directly be used or stored at -20º C in the dark.(?)*

##### FLAP secondary probes (only smiFISH)

- FLAP secondary probes are delivered lyophilized. Resuspend the secondary probes in TE buffer to reach final concentration of 100 µM.

##### Primary and secondary probes hybridization mix (only smiFISH)

- FLAP hybridization reaction is performed in PCR tube. The table below is an example of a FLAP hybridization reaction for 24 primary probes. The excel sheet provided (Supplementary File 2) can be used to adjust reagents volume depending on the number of primary probes used.

| Reagents | Volume in mix | DNA Amounts |
| --- | --- | --- |
| Primary probe mix (24 probes) | 2 µL | 40 pmol |
| Secondary probes | 0.5 µL | 50 pmol |
| NEB 3.1 (10X) | 1 µL | |
| H2O | 1.5 µL | |

In a thermocycler, anneal the primary and secondary probes by using the program below:

| Temperature | Time | Number of Cycles |
| --- | --- | --- |
| 85º C | 3 min | 1 |
| 65º C | 3 min | 1 |
| 25º C | 5 min | 1 |

*Note: lid temperature should be at 105º C*

Place hybridized probes mix on ice.

*Note: For long-term storage, keep hybridized duplexes at -20°C. The hybridized probes can go through multiple freeze-thaw cycles (2-5), without decrease of signal (Tsanov et al., 2016).*

*General note for steps II, III, IV and V: In our hands, freshly prepared solutions help ensure consistency and reproducibility of smiFISH results.*

#### II. Worm collection, sample fixation and permeabilization

1. Collect approximately 50.000 individuals with UltraPure Distilled Water ($H_2O$) into 15 mL Falcon tube.

2. Pellet worms 1 min at 1,700 rpm and discard supernatant (SN).

3. Wash worms 3 times with H2O UltraPure Distilled Water.

4. Transfer 100 µL of worm pellet into a 1.5 mL Eppendorf tube and discard water.
   *Note: Use a glass pipette to transfer the worms easily.*

5. Add 1 mL **Fixation solution (Formaldehyde 3.7%, PBS 1X, Tween-20 0.1%)** and incubate with rotation at 20º C for 40 min at 15 rpm.

6. Briefly centrifuge the samples and discard SN.

7. Wash worms with 1 mL of **PBST** (PBS 1X, Tween-20 0.1%) for 5 min room temperature (RT).

8. Briefly centrifuge the samples and discard SN.

9. To permeabilize worm cuticle, add 1 mL of **PBS Triton X-100** (PBS 1X, Triton X-100 0.1%) and incubate with rotation at 20ºC for exactly 10 min at 15 rpm.

10. Briefly centrifuge the samples and discard SN.

11. Rince worms twice with 1 mL of **PBST** for 5 min at RT and discard SN.

12. Resuspend worms in 1 mL **70 % Ethanol** and incubate with rotation at 4° C for 4 days at 10 rpm.
    *Note: in our hands, worms can be stored in Ethanol 70% for up to one week after fixation. Freshly prepared worm samples are recommended.*

#### III. Proteinase K treatment

1. After incubation in 70% Ethanol, transfer 10 µL of the worm pellet into a new 1.5 mL Eppendorf tube.

2. Allow the worms to pellet and remove 70% Ethanol.

3. Wash worms twice with 1 mL of **PBST** for 5 min at RT and remove SN.
   *Note:* for the final wash, briefly centrifuge the sample and remove the SN.

4. Add 1 ml of **Proteinase K solution** (PBS 1X, Tween-20 0.1%, proteinase K 0.4 µg/mL) and incubate with rotation at 20º C for exactly 10 min at 15 rpm.
   *Note: Keep proteinase K solution on ice before use.*

5. Briefly centrifuge the samples and discard the SN.

6. Wash worms 3 times with 1 mL **Wash Buffer** (SSC 2X, Formamide 10%, Tween-20 0.1%) for 5 min at RT and discard SN.
   *Note: for the final wash, briefly centrifuge the sample and discard the SN.*

#### IV. *In situ* hybridization

1. In a separate tube, add 2 µL of Primary and secondary probes hybridization mix (see p.1) to 98 µL of **Hybridization Buffer** (Dextran sulfate 10%, Yeast tRNA 50 µg/µL, SSC 2X, Formamide 10%, vanadylribonucleoside complex 2 mM, BSA 0.02 %) and vortex thoroughly.

2. Transfer the 100 µL smiFISH Hybridization-probe solution from step 1, in proteinase K treated worm’s pellet.

3. Incubate overnight at 37° C in the dark in a thermomixer set to 1,400 rpm with intermittent mixing for for 1 min every 30 min.

4. Next day, add 1 mL of **Wash Buffer** and vortex thoroughly.

5. Briefly centrifuge the samples and discard SN.

6. Add 1 mL of **Wash Buffer** and incubate for 30 min at 37º C.

7. Wash worms with 1 mL of **Wash Buffer** for 5 min RT.

8. Briefly centrifuge the samples and discard SN.

9. Wash worms with 1 mL **2X SSC** Buffer for 5 min at RT and discard SN.

*Note: If samples are not imaged immediately they can be stored in 2X SSC at 4° C.(Ji et Van Oudenaarden, 2012)*

#### V. Washing and mounting

1. Mix 100 µL **GLOX Buffer** (Tris-HCL pH 8.0 10 mM, Glucose 0.4% w/v, SSC 2X) with 1 µL catalase and 1 µL glucose oxidase (stock concentration : 3.7 mg/mL).
   *Note: GLOX Buffer can be store at 4º C.*

2. Remove **2X SSC** buffer and add GLOX Buffer mix to the worm pellet and mix by pipetting.

3. Place a silicone isolator (25x25x0.5mm) on a microscope slide (25x75x1mm).

4. Place 4 µL of the worm sample onto a square coverslip (24x24mm) and mix by pipetting with 1 µL of ProLong™ Diamond Antifade Mountant with DAPI.

5. Place a round cover slip (12 mm) on top of the droplet.

6. Using forceps, gently apply pressure to the round coverslip and remove excess liquid with Kimwipes.

7. Flip the square coverslip with the round coverslip attached and place it onto the silicone isolator.

8. Protect the slides from light and image the samples.

### KEY RESOURCES TABLES

| Materials | Sources | References |
| --- | --- | --- |
| Safe-Lock tubes 1.5 mL | Sarstedt | 72.706.700 |
| Safe-Lock tubes 0.2 mL | Sarstedt | 72.737.002 |
| Microscope Slides | epredia | AA00000102E01MNZ20 |
| Micro cover glasses | BRAND | 15222469 |
| Circular Cover Glasses | VWR | 631-1577 |
| Silicone isolator | Grace Bio-Labs | JTR20R-A2-0.5 |
| Kimwipes | Kimberly-Clark | KIM-7552/280 |

| Reagents | Sources | References |
| --- | --- | --- |
| Tris-EDTA (TE) Buffer pH 8.0 | Invitrogen | AM9849 |
| NEB Buffer 3.1 | New England Biolabs | B70035 |
| H2O UltraPure Distilled Water | Invitrogen | 10977-035 |
| Formaldehyde solution 36.5-38% | Sigma-Aldrich | F8775 |
| Tween-20 | Sigma-Aldrich | P1379 |
| 10X PBS Buffer pH 7.4 | Invitrogen | AM9624 |
| Triton X-100 | Biosolve | 2182332 |
| Absolut Ethanol | VWR | 219799 |
| 20X SSC Buffer | Invitrogen | AM9770 |
| 100% Formamide deionized | Ambion | 9342 |
| BSA Ultra pure | Invitrogen | AM2616 |
| Glucose oxydase from *Aspergillus niger* | Sigma-Aldrich | G2133-10KU |
| Catalase from *Aspergillus niger* | Sigma-Aldrich | C3515-25MG |
| Yeast tRNA | Invitrogen | 15401029 |
| Vanadylribonucleoside complex | Sigma-Aldrich | R3380-5ML |
| Dextran sulfate sodium sulfat from *Leuconostoc spp*. | Sigma-Aldrich | D6001-10G |
| ProLong™ Diamond Antifade Mountant with DAPI | Invitrogen | P36966 |

Protocol adapted from :


Ji, N. et Van Oudenaarden, A. (2012) « Single molecule fluorescent in situ hybridization (smFISH) of C. elegans worms and embryos », *WormBook*, p. 1-16. Disponible sur: https://doi.org/10.1895/wormbook.1.153.1.

Tsanov, N. *et al.* (2016) « smiFISH and FISH-quant - a flexible single RNA detection approach with super-resolution capability », *Nucleic Acids Research*, 44(22), p. e165. Disponible sur: https://doi.org/10.1093/nar/gkw784.
